# Timing-dependent effects of descending inputs on interlimb modulation of spinally evoked motor responses

**DOI:** 10.64898/2026.12.22.776274

**Authors:** Yousuke Tanaka, Atsushi Sasaki, Nadaka Hakariya, Hiroki Arakawa, Yume Mashiki, Ryo Aoki, Youhei Masugi, Dimitry G. Sayenko, Kimitaka Nakazawa

## Abstract

Spinal motor output is shaped by the integration of multiple neural inputs, but how cervical and lumbar spinal networks interact and how corticospinal input modulates these interactions remain unclear. In ten healthy males, spinally evoked motor potentials were elicited by lumbar transcutaneous spinal cord stimulation (tSCS) and recorded bilaterally from the tibialis anterior (TA), medial gastrocnemius, rectus femoris, and biceps femoris. Transcranial magnetic stimulation (TMS) was delivered over the primary motor cortex targeting the TA. Cervical tSCS preceded lumbar tSCS at five cervical-to-lumbar interstimulus intervals (C-L ISIs). For each participant, the C-L ISIs associated with the smallest change (20 or 40 ms) and the greatest facilitation (80 or 110 ms) of the TMS-targeted TA response were selected as the shorter- and longer-ISI conditions, respectively. Subthreshold TMS was then delivered at four TMS-to-lumbar (TMS-L) ISIs defined relative to the central conduction time (CCT−10, CCT, CCT+10, and TMS+100 ms) under both conditions. Cervical tSCS modulated lumbar responses in a C-L ISI-dependent manner across all eight muscles. At shorter C-L ISIs, facilitation was absent at CCT−10 but present at later intervals. At longer C-L ISIs, facilitation was present even at CCT−10. A three-way interaction was significant only in the target TA, where facilitation was greater at longer than shorter C-L ISIs at CCT−10 and CCT, but not at later TMS-L ISIs. These findings demonstrate that cervical conditioning reshapes the temporal profile of TMS-dependent facilitation of lumbar motor output, indicating a temporally specific interaction between interenlargement and corticospinal influences.

**New & Noteworthy:** Cervical transcutaneous spinal stimulation facilitated lumbar spinally evoked motor potentials across lower-limb muscles. Corticospinal inputs evoked by transcranial magnetic stimulation (TMS) further shaped this cervical-lumbar interaction in a timing-dependent manner in the targeted tibialis anterior. At early TMS-to-lumbar intervals, facilitation was greater with longer than shorter cervical-to-lumbar intervals. These findings indicate that descending inputs shape the expression of interenlargement influences on lumbar motor output, highlighting neuromodulatory integration across levels of the neuraxis.

## Introduction

Human motor output is shaped by the convergence of multiple neural inputs onto spinal motor circuits. Among these, descending inputs from the primary motor cortex and afferent inputs interact in a context-dependent manner to regulate spinal motoneuron excitability (Kandel et al. 2000; Knikou and Taglianetti 2006; Pierrot-Deseilligny and Burke 2005). Previous studies combining transcranial magnetic stimulation (TMS) with the soleus H-reflex have characterized the interaction between descending and afferent inputs at the level of a single lower-limb muscle (Andrews et al. 2020; Nielsen and Petersen 1995; Rossi et al. 2025). These studies demonstrated that TMS modulates H-reflex amplitude in a stimulus timing-dependent manner, with facilitation occurring even when TMS is delivered at intensities below the motor threshold. More recently, we used transcutaneous spinal cord stimulation (tSCS), which can evoke posterior root-mediated motor responses simultaneously across multiple lower-limb muscles, to examine the spatial extent of this interaction (Tanaka et al. 2026). We found that TMS-induced, timing-dependent facilitation was observed not only in the muscle targeted by TMS but also in other lower-limb muscles. Taken together, these findings indicate that TMS-evoked descending inputs can alter the excitability of spinal circuits across multiple lumbosacral spinal segments, thereby enhancing subsequent spinally evoked motor responses in a timing-dependent manner. The presence of distinct temporal windows of facilitation further suggests that multiple components of descending input with different conduction and synaptic characteristics may contribute to this modulation.

In addition to the descending cortical and afferent interactions, lumbar spinal circuits receive intersegmental inputs from more rostral spinal regions through longitudinal polysynaptic pathways, including propriospinal pathways. Previous studies have shown that cervical tSCS can modulate motor responses evoked by lumbar tSCS in lower-limb muscles, suggesting that cervical stimulation engages interenlargement spinal networks capable of influencing lumbosacral motor circuits (Atkinson et al. 2022; Pierrot-Deseilligny and Burke 2005; Sayenko et al. 2018). Thus, motor output from the lumbar spinal cord may reflect the convergence of descending cortical, afferent, and intersegmental spinal inputs. Importantly, these inputs arising from different levels of the neuraxis are transmitted through pathways with distinct conduction and synaptic characteristics. TMS-evoked descending inputs originate from the primary motor cortex and reach the lumbar spinal motoneurons primarily via the corticospinal tract, whereas cervical tSCS recruits afferent fibers and spinal networks at cervical levels that can influence lumbar circuits through long-range intersegmental pathways (Ahmad et al. 2024; Ahmad and Knikou 2025; Atkinson et al. 2022). Consequently, cortical and interenlargement inputs are likely to influence lumbar spinal circuits with different temporal profiles. However, how corticospinal inputs influence interactions between cervical and lumbar spinal networks to shape lumbar motor output remains unclear.

The effects of both TMS-evoked corticospinal volleys and cervical tSCS-evoked input on lumbar spinal circuits depend on their relative arrival times at these circuits. TMS over the primary motor cortex can be used to probe corticospinal influences on lumbar spinal excitability, and varying the timing of TMS relative to lumbar tSCS allows the temporal profile of this modulation to be characterized (Andrews et al. 2020; Carroll et al. 2001; Rossi et al. 2025). Likewise, cervical tSCS exerts timing-dependent effects on lumbar spinally evoked motor responses. Atkinson et al. (2022) demonstrated that facilitation of lower-limb spinally evoked motor responses following cervical tSCS became evident at interstimulus intervals of approximately 40 ms, consistent with the recruitment of interenlargement spinal networks. Thus, systematically varying the timing of both TMS and cervical tSCS relative to lumbar tSCS provides an experimental framework for examining how corticospinal and cervical inputs interact to modulate lumbar spinal motor output.

Therefore, the purpose of this study was to determine how corticospinal inputs and inputs from the cervical enlargement interact to modulate lumbar motor output. To address this question, we combined TMS over the left primary motor cortex (eliciting MEPs in the right TA) with cervical and lumbar tSCS. TMS and cervical tSCS were delivered as conditioning stimuli and lumbar tSCS as the test stimulus, and the timing of each conditioning stimulus relative to the test stimulus was systematically varied. We hypothesized that the interaction between corticospinal and cervical enlargement inputs would depend on their relative timing, such that effective temporal convergence of the two inputs would produce greater facilitation of lumbar spinally evoked motor responses.

## Methods

### Participants

Ten healthy male participants [age: 27.9 ± 3.3 yr, height: 1.71 ± 0.04 m, body mass: 69.3 ± 6.3 kg (mean ± SD)] participated in the present study. None of the participants had a history of neurological or musculoskeletal impairments. All participants provided written informed consent in accordance with the Declaration of Helsinki. The experimental procedures were approved by the institutional ethics committee of The University of Tokyo (533-9).

### General settings

Participants remained relaxed in the supine position throughout the experiments. This posture was chosen because it allows tSCS to preferentially activate posterior root afferent fibers, and it minimizes the influence of posture and antigravity muscle activity on spinally evoked motor potential responsiveness (Danner et al. 2016; Koceja et al. 1995). Both legs were stabilized using ankle-foot orthoses and straps to prevent movements during the experiments.

### EMG settings

Bipolar Ag/AgCl surface electrodes (Vitrode F-150S; Nihon Kohden, Tokyo, Japan) were placed over the muscles according to SENIAM recommendations (Hermens et al. 2000) after the skin had been cleaned with alcohol. The interelectrode distance was approximately 1 cm. A ground electrode was placed over the right lateral malleolus. Bipolar EMG signals were amplified (×1,000) with a multichannel EMG amplifier (MEG-6108; Nihon Kohden, Tokyo, Japan), digitized at 10 kHz with an analog-to-digital (A/D) converter (PowerLab/16SP; ADInstruments, Castle Hill, Australia), and stored on a computer for offline analysis. Lumbar tSCS-evoked spinally evoked motor potentials were recorded bilaterally from the tibialis anterior (TA), medial gastrocnemius (MG), rectus femoris (RF), and biceps femoris (BF), whereas those evoked by cervical tSCS were recorded bilaterally from biceps brachii (BB) and flexor carpi radialis (FCR). All EMG signals were processed offline using notch filters at 50 and 100 Hz, followed by a fourth-order Butterworth band-pass filter (5–900 Hz).

### Transcranial magnetic stimulation (TMS)

TMS was delivered over the left primary motor cortex using a monophasic magnetic stimulator (Magstim 200; Magstim Co., Whitland, UK) with a double-cone coil (outside diameter: 110 mm; Magstim Co., Whitland, UK). The induced current was oriented in the anterior-to-posterior direction. The coil was positioned over the optimal site (“hot spot”) for eliciting MEPs in the right TA. Because MEPs in the right TA could not be reliably elicited in one participant, stimulation was applied over the right primary motor cortex using the left TA hotspot for the participant. Coil position and direction were recorded using a neuronavigation system (Brainsight; Rogue Research Inc., Montreal, QC, Canada) to support consistent coil placement throughout the experiment. Resting motor threshold (rMT) was determined in the supine position and defined as the minimum intensity that evoked motor potentials with peak-to-peak amplitudes greater than 50 µV in at least 5 of 10 successive trials (Rossini et al. 2015), and the TMS intensity was set at 0.8 rMT [37.1 ± 7.1 % maximum stimulator output (MSO) (mean ± SD)].

### Cervical transcutaneous spinal cord stimulation (tSCS)

Cervical tSCS was delivered using a constant-current electrical stimulator (DS7A; Digitimer Ltd., United Kingdom) with a single monophasic square pulse (pulse width: 1 ms) to evoke spinally evoked motor potential in upper-limb muscles. The cervical cathode electrode (50 × 50 mm) was placed on the spine between C7 and T1 cervical spine processes on the posterior side of the neck, and the anode electrode (100 × 75 mm) was placed along the midline of the anterior side of the neck (Milosevic et al. 2019; Sasaki et al. 2021). The upper-limb motor threshold (MT) was defined as the minimum stimulation intensity at which spinally evoked motor potentials of at least 50 µV peak-to-peak amplitude were elicited in FCR [66.4 ±8.4 mA (mean ± SD)]. In 5 out of 10 participants, no evoked EMG response was detected in the FCR despite clearly visible shoulder or elbow flexion. In such cases, we defined the upper-limb MT based on the minimum intensity eliciting visible movement in at least 5 out of 10 stimuli, consistent with prior work showing that visually observed motor responses can serve as a valid proxy for EMG-based thresholds when a target muscle response is not consistently obtainable (Pridmore et al. 1998). We acknowledge that visually determined thresholds may systematically differ from EMG-based thresholds (Westin et al. 2014); however, since the primary aim of the present study was to examine the effect of putative descending propriospinal input on lumbar motoneurons, rather than to quantify the upper-limb MT, we considered the presence of visible shoulder flexion or elbow flexion (likely mediated by the deltoid or biceps brachii) sufficient to satisfy the criterion of supra-threshold stimulation in these participants. Cervical tSCS was delivered at the established upper-limb MT throughout the experiment.

### Lumbar tSCS

Lumbar tSCS was also delivered using a constant-current electrical stimulator (DS7R; Digitimer Ltd., United Kingdom) with a single monophasic square pulse (pulse width: 1 ms) to evoke spinally evoked motor potential in lower-limb muscles. The lumbar cathode electrode (50 × 50 mm) was placed over the spine between the thoracolumbar interspinous processes, and the anode electrode (100 × 75 mm) was placed on the abdomen above the umbilicus (Saito et al. 2019; Sasaki et al. 2020). The cathode was adjusted to determine the optimal stimulation location producing the largest peak-to-peak responses across all recorded lower-limb muscles. tSCS-evoked responses were tested at the T12–L1, L1–L2, and L2–L3 levels using the same stimulus intensity, and the optimal site was selected (Sayenko et al. 2015a). In all participants, the optimal stimulation site was identified at the L1–L2 level. Electrodes were fixed with adhesive tape to prevent displacement during the experiments. To determine lumbar tSCS intensity, recruitment curves were obtained for each participant by gradually increasing the tSCS intensity while recording responses from all lower-limb muscles. The lower-limb MT was defined as the minimum stimulus intensity at which reproducible and obvious responses were observed in all recorded lower-limb muscles. The lumbar tSCS intensity was set at 1.2 lower-limb MT corresponding to the ascending part of the recruitment curve, ensuring that responses across muscles remained below saturation. (Masugi et al. 2019; Sasaki et al. 2020) [66.8 ± 14.0 mA (mean ± SD)].

A paired-pulse protocol was applied for lumbar tSCS to confirm that lumbar tSCS-evoked motor potentials were trans-synaptically mediated (Courtine et al. 2007; Steele et al. 2021; Tran et al. 2024). Two tSCS pulses were delivered with a 50-ms interstimulus interval, repeated five times at 1.2 lower-limb MT. The second response was almost completely suppressed compared with the first response, and peak-to-peak amplitudes of the second responses were smaller than those of the first responses for all recorded lower-limb muscles (Figure 1). This suppression is consistent with post-activation depression, and supports the interpretation that the responses were predominantly trans-synaptically mediated (Courtine et al. 2007; Dy et al. 2010; Masugi et al. 2016, 2017; Minassian et al. 2007; Sayenko et al. 2015b).

**Figure 1.**
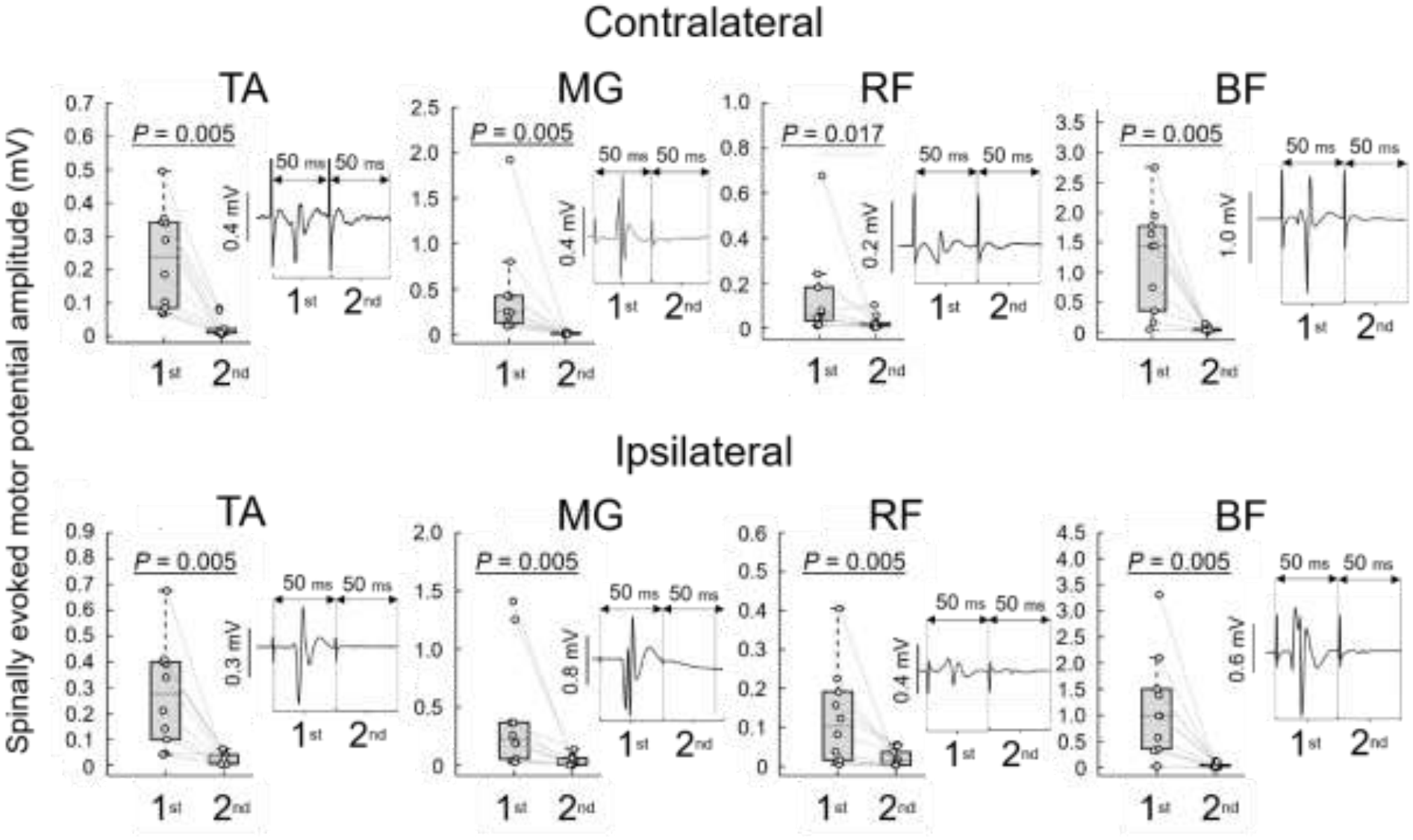
Group data for the first and second lumbar tSCS-evoked spinally evoked motor potentials elicited at 1.2 lower-limb MT. Data are shown for the tibialis anterior (TA), medial gastrocnemius (MG), rectus femoris (RF), and biceps femoris (BF) on both sides.

### Experimental protocol

Experimental protocol is shown in Figure 2. Paired stimulation of cervical and lumbar tSCS was applied to determine the interstimulus interval (ISI) at which cervical tSCS facilitated lumbar tSCS-evoked spinally evoked motor potentials. Because a previous study reported that conditioning cervical tSCS delivered more than 40 ms before test lumbar tSCS facilitated spinally evoked motor potentials in lower-limb muscles (Atkinson et al. 2022), the cervical-to-lumbar ISIs (C-L ISIs) were set at 20, 40, 60, 80, and 110 ms. Immediately after the baseline (lumbar tSCS-only) condition, the paired (cervical tSCS + lumbar tSCS) condition was delivered at each conditioning–test interval in a randomized order. For both baseline and paired conditions, five trials were delivered at each C-L ISI with an intertrial interval of 10 s. For each participant, the mean spinally evoked motor potential amplitude across trials was calculated, and the mean spinally evoked motor potential amplitude in the paired condition was normalized to that in the baseline condition. For each participant, the ISI of 20 or 40 ms was defined as the shorter-ISI condition (20 ms: n = 7, 40 ms: n = 3). The ISI of 60, 80, or 110 ms was defined as the longer-ISI condition (60 ms: n = 0, 80 ms: n = 3, 110 ms: n = 7).

**Figure 2.**
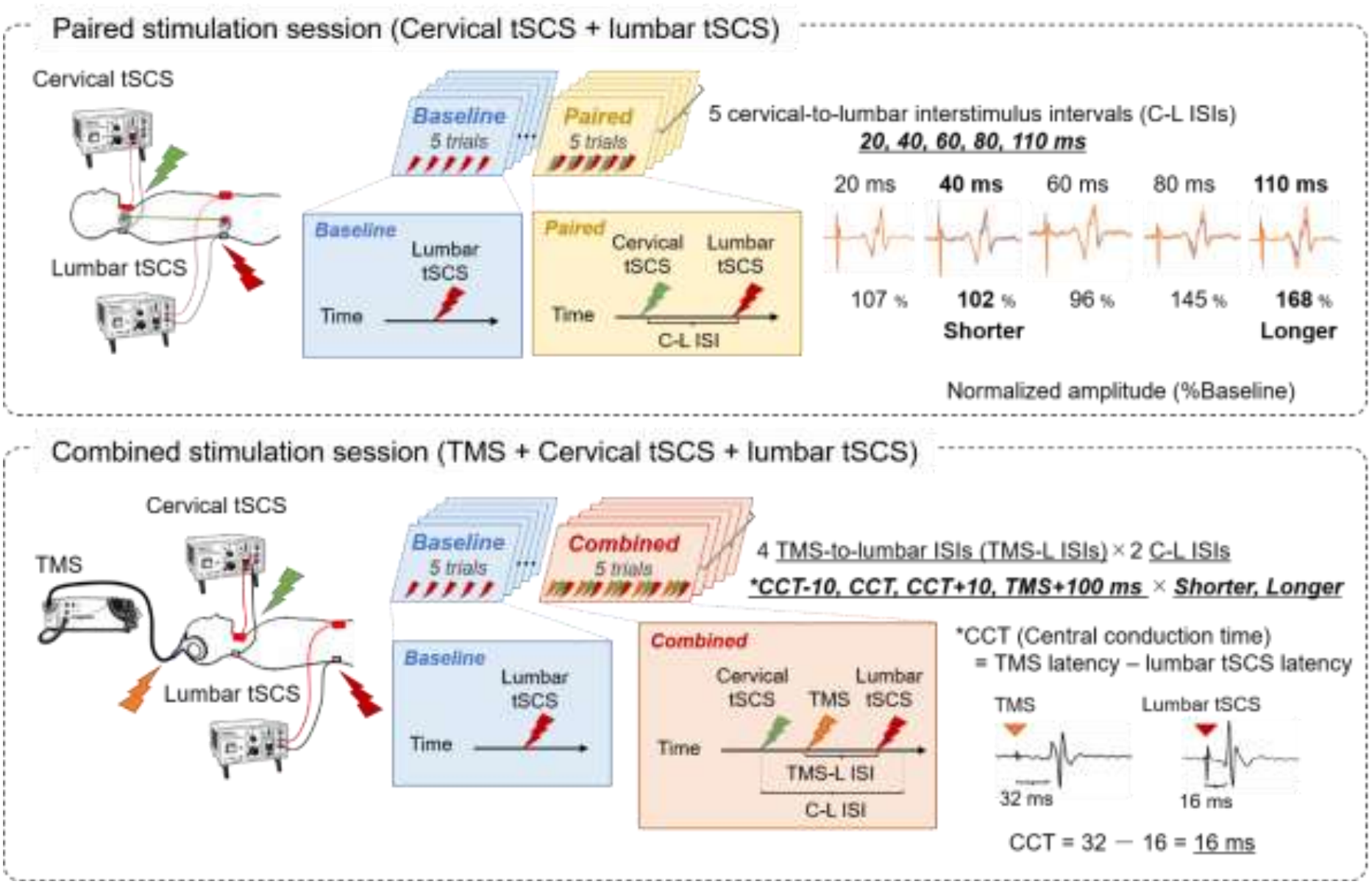
Experimental protocol. First, a paired stimulation session was performed to examine how the relative timing of cervical and lumbar transcutaneous spinal cord stimulation (tSCS) influenced lumbar motor output. Following a lumbar tSCS-only baseline condition, cervical tSCS preceded lumbar tSCS at five cervical-to-lumbar interstimulus intervals (C–L ISIs), comprising shorter intervals (20, 40, and 60 ms) and longer intervals (80 and 110 ms). Next, to investigate the effect of cervical tSCS on the timing-dependent facilitatory effects of TMS on lumbar tSCS-evoked spinally evoked motor potentials, a combined session was performed. The central conduction time (CCT) was calculated from the latencies of TMS-evoked motor potentials and lumbar tSCS-evoked spinally evoked motor potentials to determine the TMS-to-lumbar (TMS-L) ISIs. Following the lumbar tSCS-only baseline condition, combined stimulation (TMS + cervical tSCS + lumbar tSCS) was applied under a total of eight stimulation conditions, consisting of four TMS-L ISIs (CCT−10, CCT, CCT+10, and TMS+100 ms) combined with two C-L ISI conditions (shorter-ISI and longer-ISI).

After the ISIs between cervical and lumbar tSCS had been determined, the combined stimulation session (TMS + cervical tSCS + lumbar tSCS) was conducted with rest periods of up to 15 min. To determine the onset latencies of the motor-evoked potential (MEP) and the spinally evoked motor potential (sEMP) in the TA, TMS alone at rMT and lumbar tSCS alone at lower-limb MT were each delivered five times with an intertrial interval of 10 s. Onset latencies were determined visually for each trial using LabChart (ADInstruments, Castle Hill, Australia) and averaged across the five trials for each participant (MEP: 31.5 ± 4.0 ms; sEMP: 17.7 ± 2.2 ms; mean ± SD). Central conduction time (CCT) was defined as the difference between the MEP latency and the spinally evoked motor potential latency (Matsumoto and Ugawa 2024). ISIs between TMS and lumbar tSCS were defined for each participant based on the individual CCT. Four TMS-to-lumbar ISIs (TMS-L ISIs) were tested based on the results of a previous study (Tanaka et al. 2026): CCT−10, CCT, CCT+10, and TMS+100 ms. Therefore, in the combined (TMS + cervical tSCS + lumbar tSCS) condition, a total of eight ISI conditions were tested in a randomized order (cervical-to-lumbar tSCS×TMS-to-lumbar tSCS: shorter-ISI×CCT−10, shorter-ISI×CCT, shorter-ISI×CCT+10, shorter-ISI×TMS+100 ms, longer-ISI×CCT−10, longer-ISI×CCT, longer-ISI×CCT+10, and longer-ISI×TMS+100 ms). For each ISI condition, baseline lumbar tSCS-only trials were obtained immediately before the combined stimulation trials. For both baseline (lumbar tSCS-only) and combined (TMS + cervical tSCS + lumbar tSCS) conditions, five trials were delivered per ISI condition with intertrial interval of 10 seconds.

### Data analysis

Peak-to-peak amplitudes were used to quantify spinally evoked motor potential in both upper- and lower-limb muscles. These amplitudes were calculated using a custom-written MATLAB script (R2024a, The MathWorks Inc., Natick, MA, USA). Background EMG activity was quantified as the root mean square amplitude in the 50-ms window before the lumbar tSCS stimulus.

For each participant, the mean spinally evoked motor potential amplitude across trials was calculated, and the mean spinally evoked motor potential amplitudes during combined stimulation (TMS + cervical tSCS + lumbar tSCS) were normalized to the mean spinally evoked motor potential amplitudes measured during the immediately preceding baseline (lumbar tSCS-only) trials for each muscle across all ISI conditions.

### Statistical analysis

#### Paired-pulse stimulation

In the paired-pulse protocol, normality of the EMG amplitudes was assessed using the Shapiro–Wilk test. Because the data were not normally distributed, the amplitudes of the first and second responses were compared for each lower-limb muscle using the Wilcoxon signed-rank test.

#### Background EMG

Background EMG activity was analyzed separately for each muscle using a linear mixed model (LMM), with background EMG amplitude as the dependent variable. In the paired (cervical tSCS + lumbar tSCS) session, stimulation modality [baseline (lumbar tSCS-only) vs. paired stimulation], C-L ISI condition (20, 40, 60, 80, and 110 ms), and their interaction were included as fixed effects, with participant included as a random effect. In the combined (TMS + cervical tSCS + lumbar tSCS) session, stimulation modality [baseline vs. combined stimulation], C-L ISI condition [shorter-ISI vs. longer-ISI], TMS-L ISI condition (CCT−10, CCT, CCT+10, and TMS+100 ms), and their interaction were included as fixed effects, with participant included as a random effect.

#### Spinally evoked motor potential modulation in paired (cervical tSCS + lumbar tSCS) stimulation session

To compare the spinally evoked motor potential amplitude between baseline (lumbar tSCS-only) and paired (cervical tSCS + lumbar tSCS) conditions, a linear mixed model (LMM) was initially fitted separately for each muscle, with the dependent variable being spinally evoked motor potential amplitude, and stimulation modality, C-L ISI condition [shorter-ISI vs. longer-ISI], and their interaction included as fixed effects, and participant included as a random effect. The normality of model residuals was assessed for each muscle using the Lilliefors test. Because residuals deviated from normality even after log transformation of the dependent variable in most muscles (*P* < 0.05), a generalized linear mixed model (GLMM) assuming a gamma distribution with a log link function was used instead for all muscles, in order to maintain a consistent modeling approach across muscles. When a significant interaction between stimulation modality and C-L ISI condition was detected, post hoc pairwise comparisons between baseline (lumbar tSCS-only) and paired (cervical tSCS + lumbar tSCS) conditions were conducted separately for each ISI condition. *P*-values were adjusted using the Holm–Bonferroni correction.

#### Spinally evoked motor potential modulation in combined (TMS + cervical tSCS + lumbar tSCS) stimulation session

In the combined (TMS + cervical tSCS + lumbar tSCS) session, statistical models were fitted separately for each muscle to compare spinally evoked motor potential amplitude between baseline (lumbar tSCS-only) and combined conditions. An LMM was first fitted for each muscle, with the dependent variable being spinally evoked motor potential amplitude, and stimulation modality, C-L ISI condition [shorter-ISI vs. longer-ISI], TMS-L ISI condition [CCT−10 vs. CCT vs. CCT+10 vs. TMS+100], and their interactions included as fixed effects, and participant included as a random effect. The normality of model residuals was assessed for each muscle using the Lilliefors test. When residuals deviated from normality even after log transformation of the dependent variable in at least one muscle, a GLMM assuming a gamma distribution with a log link function was used instead for all muscles, in order to maintain a consistent modeling approach across muscles. For each muscle, separate models were then fitted for each combination of C-L ISI condition [shorter-ISI vs. longer-ISI] and TMS-L ISI condition [CCT−10 vs. CCT vs. CCT+10 vs. TMS+100], with stimulation modality as the sole fixed effect and participant as a random effect, in order to directly examine whether spinally evoked motor potential amplitude was significantly facilitated in the combined condition relative to baseline under each condition. This yielded eight comparisons per muscle (four TMS-L ISI conditions × two C-L ISI conditions), and *P*-values were adjusted for multiple comparisons using the Holm–Bonferroni correction within each muscle. In addition, using the full model including all fixed effects, the three-way interaction among stimulation modality, C-L ISI condition, and TMS-L ISI condition was examined for each muscle. When this interaction was significant, the simple interaction between stimulation modality and C-L ISI condition was examined separately for each TMS-L ISI condition, in order to determine whether the facilitatory effect from baseline to the combined condition differed between the shorter-ISI and longer-ISI conditions. *P*-values were adjusted using the Holm–Bonferroni correction. The significance level for all statistical tests was set at *P* < 0.05.

## Results

### Background EMG

As no significant main effects of stimulation modality, TMS-L ISI condition, or interaction effects on background EMG were observed in the LMM across all muscles during either the paired (cervical tSCS + lumbar tSCS) or combined (TMS + cervical tSCS + lumbar tSCS) sessions (*P* > 0.05), no differences in background EMG were found between the baseline (lumbar tSCS-only) and combined stimulation conditions.

### Paired (cervical tSCS + lumbar tSCS) stimulation session

The GLMM revealed a significant interaction between stimulation modality and C-L ISI condition in all measured muscles, as shown in Figure 3, indicating that the magnitude of facilitation from baseline (lumbar tSCS-only) to the paired (cervical tSCS + lumbar tSCS) condition differed between the shorter- (20, 40, and 60 ms) and longer-ISI (80 and 110 ms) conditions.

**Figure 3.**
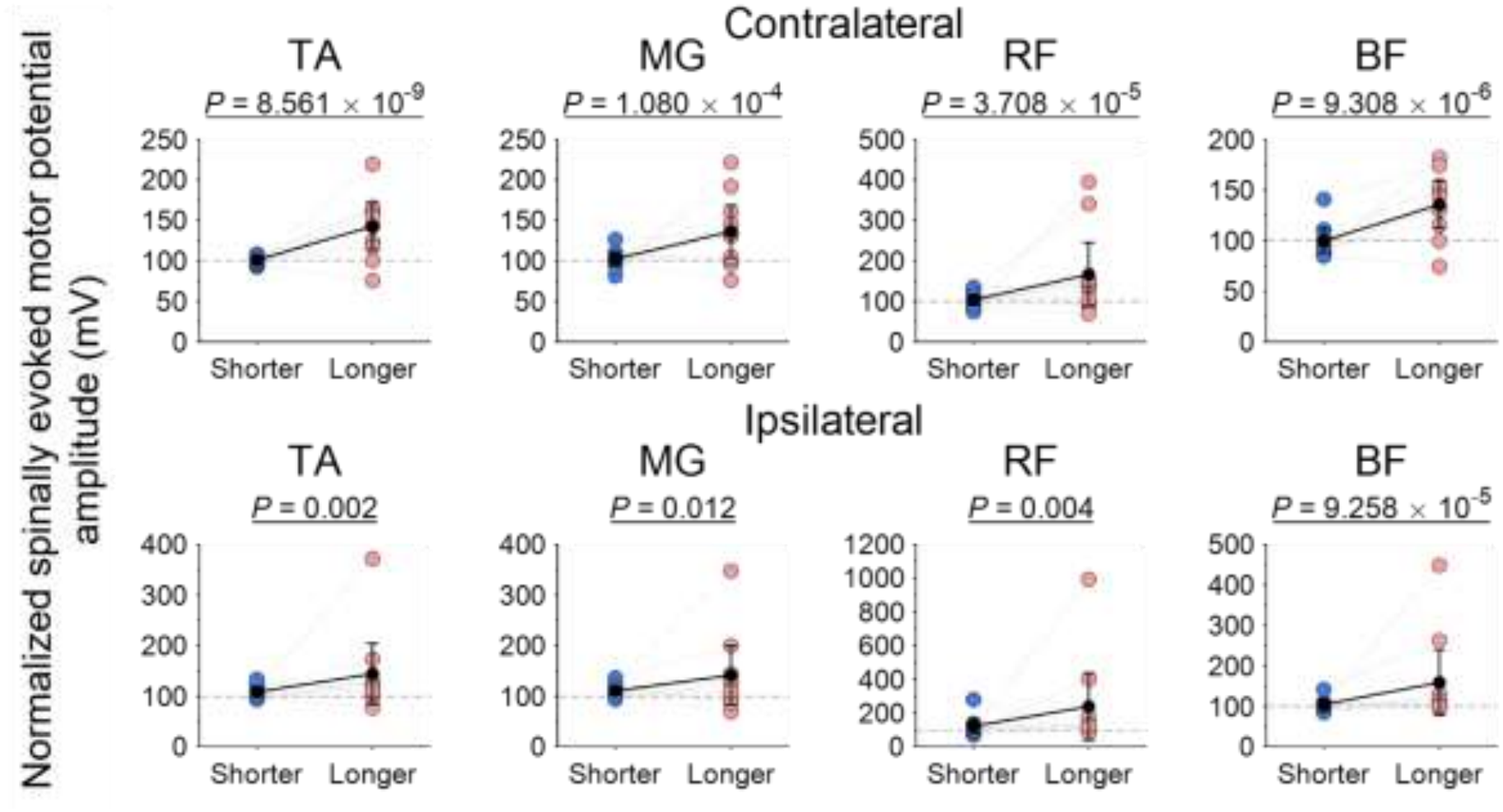
Comparison of normalized spinally evoked motor potential amplitudes between cervical-to-lumbar interstimulus interval (C-L ISI) conditions [shorter-ISI (20, 40, and 60 ms) vs. longer-ISI (80 and 110 ms)] during the paired stimulation (cervical tSCS + lumbar tSCS) session. Blue and pink data points represent the mean amplitudes across five trials for each participant in the shorter- and longer-ISI conditions, respectively. Black points represent the model-estimated means, and vertical black error bars indicate the 95% confidence intervals (CI). Spinally evoked motor potential amplitudes and 95% confidence intervals are expressed as percentages relative to the baseline (lumbar tSCS-only) condition. Laterality (contralateral or ipsilateral) refers to the primary motor cortex stimulated by transcranial magnetic stimulation (TMS). Generalized linear mixed models (GLMM) assuming a gamma distribution with a log link function were used to examine the interaction between stimulation modality [baseline vs. paired stimulation] and C-L ISI condition [shorter-ISI vs. longer-ISI], in order to determine whether differences in C-L ISI condition influenced the facilitatory effects of paired stimulation on spinally evoked motor potential amplitudes. The *P*-values represent the interaction effect of stimulation modality and C-L ISI condition for each muscle.

### Combined (TMS + cervical tSCS + lumbar tSCS) stimulation session

The results of the combined (TMS + cervical tSCS + lumbar tSCS) stimulation session are shown in Figure 4. Using the full model including all fixed effects, a significant three-way interaction among stimulation modality, C-L ISI condition, and TMS-L ISI condition was observed only in the contralateral TA, whereas no three-way interaction was detected in the remaining seven muscles (Table 1). Post hoc analyses for the contralateral TA revealed that the facilitatory effect of combined stimulation on spinally evoked motor potential amplitude, relative to baseline, was greater in the longer-ISI condition than in the shorter-ISI condition at the CCT−10 and CCT TMS-L ISI conditions (Table 2). Normalized spinally evoked motor potential amplitudes for each muscle at each TMS-L ISI condition, together with the corresponding post hoc comparisons between baseline and combined conditions, are summarized in Table 3. In the shorter-ISI condition, spinally evoked motor potential amplitudes were not facilitated at the CCT−10 TMS-L ISI condition in any of the eight muscles examined, whereas facilitation was observed at the CCT, CCT+10 (except in the ipsilateral BF), and TMS+100 TMS-L ISI conditions across nearly all muscles. In contrast, in the longer-ISI condition, spinally evoked motor potential amplitudes were facilitated across all TMS-L ISI conditions, including CCT−10, in all eight muscles examined.

**Figure 4.**
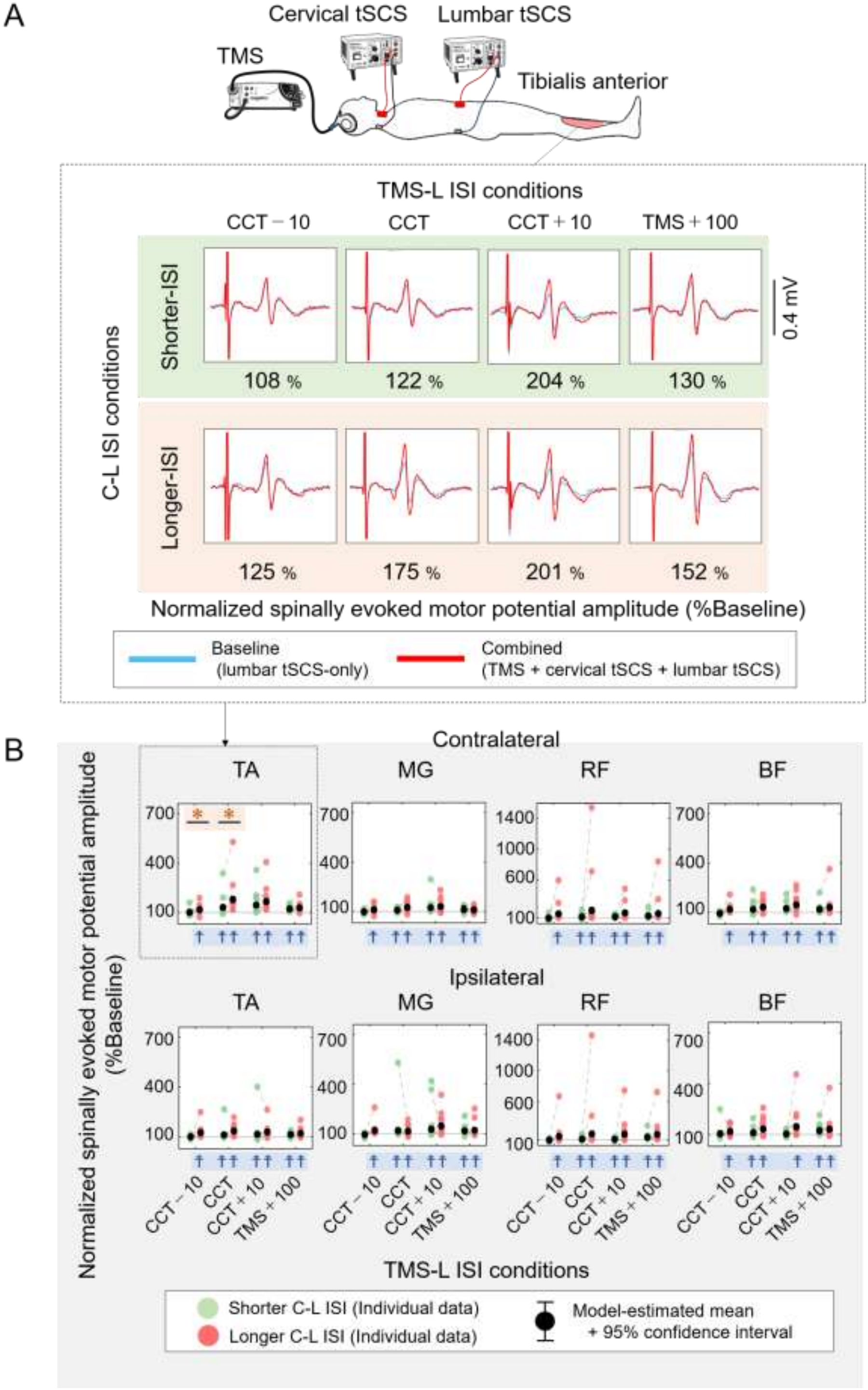
The results of combined (TMS + cervical tSCS + lumbar tSCS) stimulation session. (A) Representative spinally evoked motor potentials recorded from the tibialis anterior (TA) muscle under each TMS-L ISI condition (CCT−10, CCT, CCT+10, TMS+100 ms), shown separately for the shorter-ISI and longer-ISI conditions. Blue traces represent the baseline condition (lumbar tSCS-only), and red traces represent the combined condition (TMS + cervical tSCS + lumbar tSCS). Values below each waveform pair indicate the normalized spinally evoked motor potential amplitude, expressed as a percentage of the baseline response (%Baseline). (B) Normalized spinally evoked motor potential amplitudes (%Baseline) for the contralateral (top) and ipsilateral (bottom) TA, medial gastrocnemius (MG), rectus femoris (RF), and biceps femoris (BF) muscles, plotted across the four TMS-L ISI conditions (CCT−10, CCT, CCT+10, TMS+100). Light green and pink dots represent individual participant data for the shorter-ISI and longer-ISI conditions, respectively. Black dots and bars indicate the model-estimated mean and 95% confidence intervals (CI). ☨*P* < 0.05, baseline vs. combined spinally evoked motor potential amplitude, tested separately for the shorter-ISI and longer-ISI conditions at each TMS-L ISI condition (Holm–Bonferroni corrected); \**P* < 0.05, facilitatory effect of combined stimulation (relative to baseline) differed significantly between the shorter-ISI and longer-ISI conditions (Holm–Bonferroni corrected).

**Table 1.** Three-way interaction among stimulation modality, C–L ISI condition, and TMS–L ISI condition on spinally evoked motor potential amplitude in the combined stimulation session. Values are F statistics and *P*-values for the three-way interaction among stimulation modality [baseline (lumbar tSCS-only) vs. combined (TMS + cervical tSCS + lumbar tSCS)], C–L ISI condition (shorter-ISI vs. longer-ISI), and TMS–L ISI condition (CCT−10, CCT, CCT+10, and TMS+100), obtained from generalized linear mixed models assuming a gamma distribution with a log link function and fitted separately for each muscle, with participant as a random effect. C–L ISI, interstimulus interval between cervical and lumbar stimulation; TMS–L ISI, interstimulus interval between transcranial magnetic stimulation and lumbar stimulation; CCT, central conduction time; TA, tibialis anterior; MG, medial gastrocnemius; RF, rectus femoris; BF, biceps femoris; tSCS, transcutaneous spinal cord stimulation; TMS, transcranial magnetic stimulation. Contralateral and ipsilateral refer to the leg contralateral and ipsilateral to the TMS-targeted side, respectively.Bold type indicates *P* < 0.05.

| Outcome | F | *P*-value | Outcome | F | *P*-value |
|---|---|---|---|---|---|
| Contralateral |  |  | Ipsilateral |  |  |
| TA |  |  | TA |  |  |
| Interaction |  |  | Interaction |  |  |
| Modality × C-L ISI × TMS-L ISI | 2.889 | **0.035** | Modality × C-L ISI× TMS-L ISI | 2.588 | 0.052 |
| MG |  |  | MG |  |  |
| Interaction |  |  | Interaction |  |  |
| Modality × C-L ISI × TMS-L ISI | 2.257 | 0.080 | Modality × C-L ISI × TMS-L ISI | 1.286 | 0.278 |
| RF |  |  | RF |  |  |
| Interaction |  |  | Interaction |  |  |
| Modality × C-L ISI × TMS-L ISI | 1.732 | 0.159 | Modality × C-L ISI × TMS-L ISI | 0.527 | 0.664 |
| BF |  |  | BF |  |  |
| Interaction |  |  | Interaction |  |  |
| Modality × C-L ISI × TMS-L ISI | 1.253 | 0.289 | Modality × C-L ISI × TMS-L ISI | 1.401 | 0.241 |

**Table 2.**
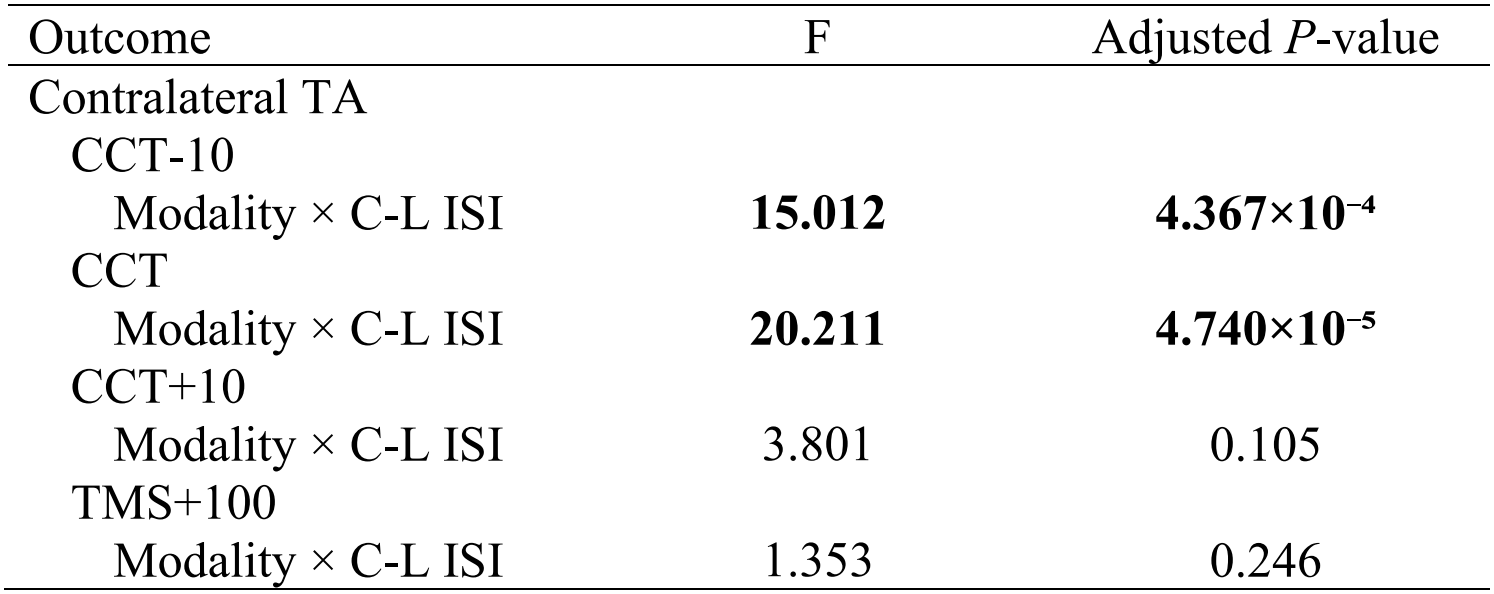
Simple interaction between stimulation modality and C–L ISI condition at each TMS–L ISI in the contralateral tibialis anterior. Values are F statistics and Holm–Bonferroni-adjusted *P*-values for the simple interaction between stimulation modality [baseline (lumbar tSCS-only) vs. combined (TMS + cervical tSCS + lumbar tSCS)] and C–L ISI condition (shorter-ISI vs. longer-ISI), examined separately at each TMS–L ISI condition. This analysis was performed as a follow-up to the significant three-way interaction detected in the contralateral TA (Table 1), in order to determine whether the facilitatory effect from baseline to the combined condition differed between the shorter-ISI and longer-ISI conditions at each TMS–L ISI. Models were generalized linear mixed models assuming a gamma distribution with a log link function, with participant as a random effect. C–L ISI, interstimulus interval between cervical and lumbar stimulation; TMS–L ISI, interstimulus interval between transcranial magnetic stimulation and lumbar stimulation; CCT, central conduction time; TA, tibialis anterior; MG, medial gastrocnemius; RF, rectus femoris; BF, biceps femoris; tSCS, transcutaneous spinal cord stimulation; TMS, transcranial magnetic stimulation. Bold type indicates *P* < 0.05.

**Table 3.** Facilitation of spinally evoked motor potential amplitude in the combined condition relative to baseline under each combination of C–L ISI and TMS–L ISI conditions. Values are spinally evoked motor potential amplitudes in the combined (TMS + cervical tSCS + lumbar tSCS) condition expressed as a percentage of the baseline (lumbar tSCS-only) amplitude, with 95% confidence intervals, together with Holm–Bonferroni-adjusted *P*-values for the effect of stimulation modality. For each muscle, separate generalized linear mixed models assuming a gamma distribution with a log link function were fitted for each combination of C–L ISI condition (shorter-ISI vs. longer-ISI) and TMS–L ISI condition (CCT−10, CCT, CCT+10, and TMS+100), with stimulation modality as the sole fixed effect and participant as a random effect. *P*-values were adjusted for the eight comparisons per muscle (four TMS–L ISI conditions × two C–L ISI conditions). C–L ISI, interstimulus interval between cervical and lumbar stimulation; TMS–L ISI, interstimulus interval between transcranial magnetic stimulation and lumbar stimulation; CCT, central conduction time; TA, tibialis anterior; MG, medial gastrocnemius; RF, rectus femoris; BF, biceps femoris; tSCS, transcutaneous spinal cord stimulation; TMS, transcranial magnetic stimulation. Bold type indicates *P* < 0.05.13

|  | C-L ISI condition |  |  |  |  |  |  |  |
|  | Shorter ISI |  |  |  | Longer ISI |  |  |  |
|  | TMS-L ISI condition |  |  |  | TMS-L ISI condition |  |  |  |
|  | CCT −10 | CCT | CCT +10 | TMS +100 | CCT −10 | CCT | CCT +10 | TMS +100 |
|---|---|---|---|---|---|---|---|---|
| Contralateral |  |  |  |  |  |  |  |  |
| TA |  |  |  |  |  |  |  |  |
| Amplitude (%) | 100.7 | 130.6 | 144.8 | 121.8 | 117.7 | 176.8 | 165.6 | 128.1 |
| 95% CI | (94.9-106.9) | (119.1-131.5) | (131.5-159.4) | (115.9-128.0) | (110.7-125.1) | (161.2-194.0) | (151.6-180.8) | (121.0-135.6) |
| Adjusted *P*-value | 0.805 | **2.659×10<sup>−7</sup>** | **6.348×10<sup>−11</sup>** | **2.555×10<sup>−11</sup>** | **1.333×10<sup>−6</sup>** | **1.835×10<sup>−20</sup>** | **1.040×10<sup>−18</sup>** | **6.321×10<sup>−13</sup>** |
| MG |  |  |  |  |  |  |  |  |
| Amplitude (%) | 97.9 | 107.5 | 121.2 | 110.8 | 110.7 | 124.5 | 129.4 | 109.5 |
| 95% CI | (93.2-102.9) | (101.7-113.7) | (113.5-129.4) | (105.9-115.9) | (104.6-117.2) | (117.2-132.2) | (120.9-138.4) | (104.1-115.3) |
| Adjusted *P*-value | 0.402 | **0.023** | **4.645×10<sup>−7</sup>** | **1.020×10<sup>−4</sup>** | **0.002** | **8.088×10<sup>−10</sup>** | **1.673×10<sup>−10</sup>** | **0.002** |
| RF |  |  |  |  |  |  |  |  |
| Amplitude (%) | 100.1 | 117.7 | 119.3 | 127.0 | 154.1 | 186.9 | 166.7 | 155.5 |
| 95% CI | (93.5-107.2) | (106.3-130.2) | (111.8-127.4) | (116.6-138.2) | (135.3-175.6) | (158.9-219.6) | (149.8-185.5) | (136.9-176.7) |
| Adjusted *P*-value | 0.973 | **0.004** | **1.561×10<sup>−6</sup>** | **8.559×10<sup>−7</sup>** | **1.183×10<sup>−8</sup>** | **8.314×10<sup>−11</sup>** | **1.360×10<sup>−14</sup>** | **3.560×10<sup>−9</sup>** |
| BF |  |  |  |  |  |  |  |  |
| Amplitude (%) | 94.4 | 116.9 | 122.2 | 118.7 | 118.0 | 131.4 | 143.8 | 131.2 |
| 95% CI | (88.5-100.7) | (108.2-126.3) | (114.1-130.9) | (110.6-127.4) | (109.8-126.9) | (123.1-140.2) | (132.6-155.9) | (119.3-144.2) |
| Adjusted *P*-value | 0.078 | **2.327×10<sup>−4</sup>** | **4.892×10<sup>−7</sup>** | **2.078×10<sup>−5</sup>** | **4.312×10<sup>−5</sup>** | **3.215×10<sup>−12</sup>** | **2.059×10<sup>−13</sup>** | **7.386×10<sup>−7</sup>** |
| Ipsilateral |  |  |  |  |  |  |  |  |
| TA |  |  |  |  |  |  |  |  |
| Amplitude (%) | 102.3 | 111.5 | 113.8 | 115.5 | 125.9 | 136.4 | 130.1 | 122.2 |
| 95% CI | (97.5-107.4) | (104.9-118.5) | (105.4-122.8) | (110.2-120.9) | (118.3-134.0) | (129.4-143.8) | (122.4-138.2) | (115.8-129.1) |
| Adjusted *P*-value | 0.351 | **0.002** | **0.002** | **6.116×10<sup>−8</sup>** | **3.732×10<sup>−10</sup>** | **3.240×10<sup>−12</sup>** | **9.928×10<sup>−13</sup>** | **3.464×10<sup>−10</sup>** |
| MG |  |  |  |  |  |  |  |  |
| Amplitude (%) | 95.7 | 114.8 | 127.1 | 118.1 | 117.9 | 115.9 | 147.0 | 122.3 |
| 95% CI | (91.0-100.8) | (106.3-124.0) | (108.9-148.4) | (109.0-127.9) | (107.7-129.0) | (107.5-124.9) | (132.9-162.6) | (112.2-133.3) |
| Adjusted *P*-value | 0.096 | **0.002** | **0.005** | **4.410×10<sup>−4</sup>** | **0.002** | **8.982×10<sup>−4</sup>** | **1.749×10<sup>−10</sup>** | **8.220×10<sup>−5</sup>** |
| RF |  |  |  |  |  |  |  |  |
| Amplitude (%) | 100.8 | 113.3 | 111.5 | 137.7 | 143.8 | 171.7 | 174.4 | 170.0 |
| 95% CI | (94.8-107.2) | (106.4-120.7) | (104.8-118.6) | (127.7-148.4) | (127.9-161.7) | (149.1-197.7) | (154.5-196.9) | (151.5-190.8) |
| Adjusted *P*-value | 0.794 | **4.734×10<sup>−4</sup>** | **0.001** | **1.635×10<sup>−12</sup>** | **6.526×10<sup>−8</sup>** | **8.661×10<sup>−11</sup>** | **7.458×10<sup>−14</sup>** | **7.278×10<sup>−14</sup>** |
| BF |  |  |  |  |  |  |  |  |
| Amplitude (%) | 102.8 | 109.7 | 102.8 | 118.6 | 117.3 | 131.0 | 143.4 | 131.5 |
| 95% CI | (95.0-111.2) | (103.2-116.6) | (97.4-108.5) | (110.3-127.5) | (110.5-124.5) | (120.9-142.0) | (129.5-158.8) | (118.9-145.4) |
| Adjusted *P*-value | 0.604 | **0.010** | 0.604 | **3.790×10<sup>−5</sup>** | **3.320×10<sup>−6</sup>** | **1.141×10<sup>−8</sup>** | **2.393×10<sup>−9</sup>** | **2.736×10<sup>−6</sup>** |

## Discussion

The present study investigated how corticospinal and cervical inputs interact in a timing-dependent manner with lumbar spinal motor output. We demonstrated that corticospinal input shapes the expression of cervical-lumbar facilitation in a timing-dependent manner. Under the shorter C-L ISI condition, combined stimulation produced no detectable facilitation of lumbar responses compared with lumbar tSCS alone when TMS was delivered at CCT−10, but facilitation emerged at CCT and later timings. Under the longer C-L ISI condition, facilitation was present at all tested timings, including CCT−10, before the estimated arrival of TMS-evoked descending input at lumbar spinal circuits. The difference in facilitation between the two cervical conditioning conditions varied significantly with TMS timing only in the targeted TA. In this muscle, combined stimulation produced greater facilitation with longer than shorter C-L intervals at CCT−10 and CCT. At CCT+10 and TMS+100 ms, no statistically detectable difference was found between the cervical conditioning conditions. These findings suggest that descending input can selectively shape the expression of broadly distributed cervical influences on lumbar motor output.

### Timing-dependent modulation by cervical tSCS

During the paired stimulation session, cervical tSCS produced minimal modulation of lumbar spinally evoked motor potentials at the selected shorter C–L ISIs (20 or 40 ms) and greater facilitation at the longer C–L ISIs (80 or 110 ms). Median normalized response amplitudes ranged from 96.6% to 106.6% of baseline across recorded lower-limb muscles under the shorter-ISI condition, compared with 112.6% to 149.2% under the longer-ISI condition. These results are consistent with previous work demonstrating that cervical tSCS can facilitate lumbar tSCS-evoked responses across lower-limb muscles, with facilitation emerging at longer intervals (Atkinson et al. 2022). The contrasting response profiles at shorter and longer intervals provides a temporal framework for examining how corticospinal input shapes cervical-lumbar facilitation.

A plausible substrate for this effect is transmission through long intersegmental spinal pathways linking the cervical and lumbosacral enlargements, including propriospinal connections (Atkinson et al. 2020, 2022). Atkinson et al. (2022) reported that descending interlimb facilitation generally began at approximately 40–60 ms after cervical stimulation and persisted at longer intervals, consistent with transmission through intraspinal networks. However, longer-loop supraspinal pathways may also contribute at later intervals (Atkinson et al. 2020, 2022; Delwaide and Schepens 1995; Kagamihara et al. 2003). The longer-ISI condition was 110 ms in 7 of the 10 participants and 80 ms in the remaining 3, leaving sufficient time for potential supraspinal contributions, particularly at 110 ms. The present data, however, cannot distinguish the relative contributions of these pathways.

### Timing-dependent effects during combined stimulation

During combined stimulation session, the facilitatory effect of TMS on lumbar spinally evoked motor potentials depended on its timing relative to lumbar tSCS. This finding is consistent with previous reports of timing-dependent interactions between TMS-evoked descending inputs and afferent inputs to spinal circuits (Andrews et al. 2020; Nielsen and Petersen 1995; Rossi et al. 2025; Roy et al. 2014; Sayenko et al. 2018; Tanaka et al. 2026).

Under the shorter-ISI condition, cervical tSCS produced minimal net modulation of the TMS-targeted TA response. With TMS added in the combined stimulation session, no detectable facilitation was observed at CCT−10 in any muscle, whereas facilitation emerged at CCT and CCT+10 in nearly all muscles. At CCT and CCT+10, the relative timing of descending and afferent inputs may have favored convergence within lumbar spinal circuits and increased response amplitudes (Nielsen and Petersen 1995; Pierrot-Deseilligny and Burke 2005; Rothwell et al. 1991).

Facilitation was also observed at TMS+100 ms condition, indicating that facilitation extended beyond the early intervals. Previous studies have similarly demonstrated temporally distinct early and late effects of TMS on spinal excitability, suggesting that different neural processes may contribute across conditioning intervals (Akalu et al. 2023; Fisher et al. 2021; Peterson et al. 1975; Taccola et al. 2025). This later facilitation may therefore involve longer-lasting polysynaptic spinal or supraspinal processes, although the present experiment does not allow a specific descending pathway to be identified.

A distinct temporal pattern was observed under the longer-ISI condition. Spinally evoked motor potentials were facilitated in all eight recorded muscles at all four intervals between TMS and lumbar tSCS. Given the widespread facilitatory effect of cervical tSCS observed in the paired stimulation session, the facilitation at CCT−10 across all muscles may partly reflect the interenlargement influence of cervical conditioning (Atkinson et al. 2022).

Despite this widespread facilitation, a significant three-way interaction among stimulation modality (baseline vs. combined), C-L ISI condition (longer-ISI vs. shorter-ISI), and the timing of TMS relative to lumbar tSCS was observed only in the TMS-targeted TA. In this muscle, facilitation was greater under the longer-ISI condition than under the shorter-ISI condition at CCT−10 and CCT, whereas no statistically detectable difference was found at CCT+10 or TMS+100 ms.

At CCT−10, the facilitation under the longer-ISI condition was expressed across all eight muscles, suggesting that it predominantly reflected the widespread interenlargement influence of cervical conditioning. The broad distribution of this effect argues against a mechanism primarily dependent on the TMS-targeted corticospinal input. At CCT, by contrast, facilitation was already evident under the shorter-ISI condition and was further enhanced by longer-ISI conditioning in the TMS-targeted TA. This pattern is consistent with effective temporal convergence between TMS-evoked corticospinal input and cervical interenlargement influences within lumbar spinal circuits (Nielsen and Petersen 1995; Pierrot-Deseilligny and Burke 2005; Rothwell et al. 1991). This relatively strong corticospinal projections to TA motoneurons may have made this interaction particularly evident in the TMS-targeted muscle (Brouwer and Ashby 1992).

At CCT+10 and TMS+100, no statistically detectable difference in facilitation was found between the shorter-ISI and longer-ISI conditions. One possible explanation is that the later effects of cervical conditioning and TMS recruit partially overlapping spinal or supraspinal processes, potentially including reticulospinal influences, thereby limiting additional facilitation through saturation or occlusion (Schieppati et al. 1990). Although the specific pathways cannot be identified from the present data, these findings support a timing-dependent interaction between corticospinal input and cervical-lumbar facilitation, most clearly expressed in the targeted TA.

## Conclusion

Timing shapes how cervical spinal and corticospinal inputs combine to influence lumbar motor output. Cervical tSCS produced widespread facilitation across lower-limb muscles, while corticospinal input shaped the expression of cervical-lumbar facilitation within specific temporal windows, most clearly in the targeted TA. These findings suggest that coordinating brain and multisite spinal stimulation could combine broadly distributed spinal facilitation with more selective descending modulation. This strategy warrants investigation in conditions with impaired corticospinal transmission, including incomplete spinal cord injury.

## GRANTS

This work was supported by the JSPS BRIDGE Fellowship Program for FY2024 (#BR240406).

